# NAD(P)H quinone oxidoreductases: Novel regulators of biofilm formation and pathogenesis in *Pseudomonas aeruginosa*

**DOI:** 10.64898/2026.12.20.775576

**Authors:** C. Stylianou, B.S. Ivanov, S.M. Holland, V. Crescente, L. Cullen, G.L. Nicholson McCracken, M Fielder, E Polycarpou, D. Arends, G.M. Preston, L.G. Dover, A. Ryan

## Abstract

Antimicrobial resistance is a growing global health threat, increasing the need for alternative therapeutic strategies, including approaches that target bacterial virulence rather than viability. *Pseudomonas aeruginosa* is an important opportunistic and nosocomial pathogen that is particularly difficult to treat because of its intrinsic and acquired antimicrobial resistance and its capacity to form persistent biofilms.

NAD(P)H-dependent quinone oxidoreductases (NQOs) are ubiquitous bacterial redox enzymes that have primarily been associated with oxidative stress defence, but their contribution to virulence-associated phenotypes remains poorly understood. To investigate this, we generated eight single-gene deletion strains lacking representative members of major NQO families in *P. aeruginosa*, assessed their effects using a range of virulence-associated phenotypic assays, and assessed selected phenotypes using genetic complementation. Deletion of individual NQO genes affected several virulence-associated traits, including motility, biofilm formation, extracellular proteolytic activity and pyocyanin production. The magnitude and spectrum of these effects varied between mutants, with azoreductase deletions producing some of the broadest phenotypic changes, while deletion of MdaB reduced biofilm formation and pyocyanin production without a major growth phenotype. These findings show that individual bacterial NQOs make distinct contributions to virulence-associated physiology in *P. aeruginosa* and identify selected NQOs, including azoreductases and MdaB, as candidates for further evaluation as anti-virulence targets.

## Introduction

In 2021, bacterial antimicrobial resistance (AMR) was directly responsible for an estimated 1.14 million deaths worldwide, with this figure projected to rise to approximately 1.9 million by 2050 alongside a substantial increase in AMR-associated mortality and economic burden (Collaborators, 2024;McDonnell A, 2024). This escalating threat creates an urgent need for new therapeutic strategies and novel antibacterial targets.

A promising alternative is the development of anti-virulence therapies, which target mechanisms required for host colonisation and pathogenesis rather than essential bacterial processes such as transcription and translation (Dickey *et al*., 2017). Because these approaches do not necessarily inhibit bacterial growth, they have been proposed to apply less selective pressure for resistance compared with conventional antibiotics (Gadar and McCarthy, 2023). This strategy has already reached clinical use with the FDA-approved anti-toxin antibody bezlotoxumab for the prevention of recurrent *Clostridium difficile* infection, while several additional anti-virulence agents are currently undergoing clinical development (Butler *et al*., 2023).

*Pseudomonas aeruginosa* is a Gram-negative opportunistic pathogen and a major cause of hospital-acquired infections worldwide. In 2021, it was the most common cause of ICU-associated pneumonia and the third most common cause of ICU-associated urinary tract infections in Europe (ECDC, 2024), with *P. aeruginosa* ventilator-associated pneumonia reported to have mortality rates exceeding 40% (Micek *et al*., 2015;Thaden Joshua *et al*., 2017). It predominantly affects immunocompromised patients and is particularly important in cystic fibrosis, where chronic infection remains common (Naito *et al*., 2025). Treatment is further complicated by its intrinsic and acquired antimicrobial resistance, as well as its capacity to form persistent biofilms and deploy multiple interacting virulence mechanisms (Antimicrobial Resistance, 2022;Zhang *et al*., 2025), making *P. aeruginosa* an important target for the development of alternative anti-virulence strategies.

NAD(P)H-dependent quinone oxidoreductases (NQOs) comprise a diverse group of flavin-dependent redox enzymes distributed across bacteria, archaea and eukaryotes (Laskowski *et al*., 2002;Patridge and Ferry, 2006;Sollner *et al*., 2007;Ryan *et al*., 2014;Ullmann *et al*., 2014;Hitchings *et al*., 2026). Even JCVI-syn3.0 the synthetic organism with the smallest self-replicating genome encodes a member of this family, although not essential for survival the designers determine it is quasi essential (Hutchison *et al*., 2016). In humans, altered expression or inactivating mutations in NQO1 have been linked to multiple cancers (Zhou *et al*., 2022), and NQO1 has been implicated in the regulation of cell-cycle progression (Oh *et al*., 2023), apoptosis (Zhou *et al*., 2019) and translation (Di Francesco *et al*., 2016).

Although these enzymes have been extensively studied in eukaryotic systems, considerably less is known about their physiological roles in bacteria.

Bacterial NQOs are most commonly associated with antioxidant defence and protection from oxidative stress (Wang and Maier, 2004;Gonzalez *et al*., 2005;Green *et al*., 2014;Rossi *et al*., 2021). This function is particularly relevant during infection, when pathogens must withstand reactive oxygen species (ROS) generated by macrophages and neutrophils, as well as ROS produced by bronchial epithelial cells (Rada and Leto, 2010). Consistent with this role, deletion of NQO genes in several bacterial species significantly attenuates infectivity in mammalian models (Wang and Maier, 2004;Rakhimova *et al*., 2008;Kraemer *et al*., 2009;Avican *et al*., 2015;Shimokawa *et al*., 2025), suggesting that NQOs may contribute to bacterial virulence. Human NQOs are already established drug targets. NQO1 is targeted by chemotherapeutic agents (Khan *et al*., 2024), while NQO2 binds resveratrol at sub-micromolar concentrations (Buryanovskyy *et al*., 2004) and is an off-target of several kinase inhibitors (Klaeger *et al*., 2017). Together, these observations support further investigation of bacterial NQOs as potential anti-virulence targets, while highlighting the importance of achieving selectivity over human homologues.

Bacterial NQOs are distributed across several distinct families, reflecting the substantial sequence diversity within the NQO superfamily (Ryan *et al*., 2014). The most common include the azoreductases, tryptophan repressor-binding protein A (WrbA), modulator of drug activity B (MdaB), chromate reductase (ChrR) and arsenic resistance protein H (ArsH).

Representatives of each of these families are encoded by the *P. aeruginosa* PAO1 genome, and we have previously characterised the activities of all eight NQOs in this strain (Ryan *et al*., 2010;Ryan *et al*., 2014;Crescente *et al*., 2016). This makes *P. aeruginosa* PAO1 a well-defined system in which to investigate the physiological roles of bacterial NQOs. Analysis of the Pseudomonas genome database (Winsor *et al*., 2015) using DIAMOND BLAST (Buchfink *et al*., 2015) further indicates that these genes are highly conserved across P. aeruginosa strains, with close homologues (>95% sequence identity) of the eight NQO genes present in more than 97% of 7,982 analysed strains.

Despite evidence linking bacterial NQOs to infectivity, it remains unclear how loss of these enzymes affects the specific virulence-associated processes that contribute to *P. aeruginosa* pathogenesis. Here, we generated targeted single-gene deletion strains for eight conserved NQOs in *P. aeruginosa* PAO1 and used genetic complementation to assess their contribution to key virulence-associated phenotypes, including motility, biofilm formation and the production of secreted virulence factors. This approach allowed us to define the contribution of individual NQOs to *P. aeruginosa* virulence-associated physiology and to evaluate their potential as anti-virulence targets.

## Methods

### **Generation of unmarked** ΔNQO *P. aeruginosa* strains

Eight NQO gene knockout strains of *P. aeruginosa* PAO1(table 1 (Stover *et al*., 2000)) were generated using the pFOGG plasmid (Cianfanelli *et al*., 2020;Maffei *et al*., 2024). These deletions resulted in complete removal of the open reading frame. Gibson assembly was used to clone 500 bp regions, upstream and downstream of the genes of interest (sequences were taken from the *Pseudomonas* genome database (Winsor *et al*., 2015)), into pFOGG. Primers were designed using the NEBuilder assembly tool (NEB, 2024) (Supplementary Table 1) and PCR was performed using Verifi polymerase (PCRBio). PCR products were purified using PCR and DNA clean up kit (NEB), and NEBuilder HiFi DNA assembly master mix (NEB, E2621) was used to combine the PCR fragments. These reactions were transformed into *Escherichia coli* EC100D pir+ cells (LGC) followed by selection on LB agar supplemented with 30 μg/mL gentamicin (TCI). Plasmids were extracted using the Monarch plasmid miniprep kit (NEB) and confirmed via sequencing (Eurofins genomics).

**Table 1:** List of ΔNQO strains generated in *P. aeruginosa* PAO1 and summary of observed phenotypic changes

| Enzyme Class | Gene | Phenotype |  |  |  |  |  |  |  |
|  |  | Paraquat MIC | Growth | Swim | Swarm | Biofilm | Pyocyanin | Extracellular proteolytic activity | Cell length |
|---|---|---|---|---|---|---|---|---|---|
| Azoreductase | *pa0785* | ↓ | X | ↓ | ↓ | ↓ | - | ↑ | ↑ |
|  | *pa1962* | ↓ | X | ↑ | - | - | ↓ | ↓ | - |
|  | *pa3223* | - | X | - | - | ↓ | - | ↑ | - |
| MdaB | *pa2580* | ↓ | - | - | - | ↓ | ↓ | - | ↓ |
| WrbA | *pa0949* | - | X* | ↓ | - | - | ↓**\*** | ↑ | ↓ |
| ArsH | *pa2280* | - | X* | - | ↓ | ↓ | - | ↑ | ↑ |
| ChrR | *pa1204* | - | X | - | ↓ | - | - | ↑ | - |
| hNQO2 homologue | *pa4975* | - | - | ↓ | - | - | ↓ | - | ↑ |

pFOGG plasmids were introduced into *P. aeruginosa* PAO1 via conjugation using *E. coli* JKe201 as the donor strain (Harms *et al*., 2017), and positive transformants were selected on LB agar supplemented with 50 μg/mL gentamicin. Second-crossover mutants were counterselected on no-salt LB agar supplemented with 20% (w/v) sucrose and 0.5 μg/mL anhydrotetracycline (Fisher). Gene deletion in gentamicin-sensitive colonies was confirmed via colony PCR using gene specific primers. Genomic DNA was purified from ΔNQO strains using a Monarch Spin gDNA extraction kit (NEB) prior to whole genome sequencing (Eurofins genomics).

### Genome alignment and variant calling

Paired-end sequencing reads from the eight *P. aeruginosa* ΔNQO strains and the parental strain were aligned to the *P. aeruginosa* PAO1 reference genome (GCF_000006765.1). The reference genome was compressed using bgzip and indexed with BWA index and SAMtools faidx.

Read alignment was performed using BWA-MEM v0.7.17+ (Li and Durbin, 2009) with 4 threads. SAM output was converted to BAM format, sorted by genomic coordinates, and indexed using SAMtools v1.9+ (Li *et al*., 2009;Danecek *et al*., 2021).

Variant calling employed BCFtools mpileup with minimum mapping quality 30, followed by BCFtools call with multiallelic and variant-only modes. High-confidence variants were filtered (QUAL≥200, DP≥100) and output as VCF files (Danecek *et al*., 2021).

### Complementation of ΔNQO strains

Complementation was achieved using a pUC18-mini-Tn7T-Gm-GW plasmid (Addgene, 64961 (Choi and Schweizer, 2006)). Primers were designed for all eight NQO genes to allow PCR of 200-250 bp of upstream sequence as well as the coding sequence. All cloned upstream regions are predicted to have σ70 promoter sites (p <0.005) by *Pseudomonas* specific Sapphire.CNN (Coppens *et al*., 2022). Primers also incorporated AttB adapter sequences for use in Gateway cloning. PCR was performed using Verifi polymerase and products were cloned into pDONR221 plasmid (Fisher) via a BP clonase II reaction (Fisher). The BP clonase reaction was transformed into *E. coli* DH10B (Fisher) and selected on LB agar supplemented with 50 μg/mL kanamycin (TCI). The NQO genes were then subcloned into pUC18-mini-Tn7T-Gm-GW via an LR clonase II reaction (Fisher) reaction. The LR clonase reaction was transformed into *E. coli* DH10B and selected on LB agar supplemented with 30 μg/mL gentamicin. The resulting plasmid sequence was confirmed by sequencing (Eurofins genomics).

Sequence-confirmed *P. aeruginosa* ΔNQO strains were made electrocompetent as described previously (Choi *et al*., 2006). pUC18-mini-Tn7T-Gm plasmids encoding the genes of interest were co-transferred with pTns2 helper plasmid (Addgene (Choi *et al*., 2005)) into the *P. aeruginosa* PAO1 ΔNQO strains by electroporation. Transformants were selected by growth on LB agar supplemented with 50 μg/mL gentamicin. Selective insertion of the gene of interest into the *P. aeruginosa* genome downstream of *glmS* was confirmed via PCR as described previously (Choi and Schweizer, 2006).

The gentamicin resistance gene introduced on the transposon during complementation was removed using a Flp recombinase encoded by the pNUES20 plasmid. pNUES20 was introduced via electroporation as described previously and transformants were selected on LB agar supplemented with 30 μg/mL tetracycline (Apollo). Gentamicin-sensitive colonies were then cured of pNUES20 via growth on no-salt LB agar supplemented with 20% (w/v) sucrose. Loss of the plasmid was confirmed by tetracycline sensitivity and PCR using primers specific for the tetracycline resistance gene.

### Paraquat sensitivity

The sensitivity of *P. aeruginosa* ΔNQO strains to paraquat (Merck) was determined in Mueller Hinton broth (Merck) via microbroth dilution as described previously (Alzaidi *et al*., 2025).

### Virulence phenotype characterisation

The following protocols were adapted from Filloux and Ramos (Filloux and Ramos, 2014).

### Motility

Swimming experiments were performed in M9 minimal media (Protocols, 2010) supplemented with 0.3% (w/v) agar whereas swarming experiments were performed in M9 media with 0.5% (w/v) agar. Overnight cultures were normalised to an OD_600_ of 0.5 in fresh LB broth. For swarming motility assays, 2.5 μL of normalized culture was spotted onto the surface of the agar. For swimming motility assays, plates were inoculated by puncturing the agar halfway through using a pipette tip dipped in normalized culture. Plates were incubated upright for 24 h at 37 °C, after which the diameter of the colony was measured.

### Biofilm Formation

Overnight cultures of the parental and ΔNQO *P. aeruginosa* strains were normalised to an OD of 0.1 in LB broth. Subsequently, 200 μL aliquots of the normalised cultures were transferred to sterile flat-bottomed 96-well plates and incubated at 37 °C for 24 h. Planktonic cells were then removed, and each well was washed twice with sterile phosphate-buffered saline. Plates were dried at 60 °C for 45 min to fix the biofilms, which were stained with 150 μL of 0.1% (w/v) crystal violet for 15 min. Excess crystal violet was removed and the plates were washed with distilled water three times and dried at 37 °C for 30 min. Bound crystal violet was solubilised with 200 μL of 33% (v/v) glacial acetic acid for 30 min at room temperature and absorbance was measured at 595 nm using a Spark Tecan plate reader.

### Pyocyanin

Pyocyanin was extracted from 5 mL cultures of parental and ΔNQO *P. aeruginosa* strains grown in LB broth for 16 h at 37 °C. Cells were removed via centrifugation at 4,500 × g for 5 min. 3 mL of chloroform were added to the clarified media and mixed thoroughly. The chloroform layer was carefully transferred to a separate tube, followed by the addition of 1 mL of 0.2 M HCl and thorough mixing. Finally, the aqueous layer was collected, and absorbance was measured at 520 nm. Absorbance readings were then normalised to the OD_600_ of the original culture.

### Extracellular proteolytic activity

To measure extracellular protease secretion, single colonies of ΔNQO strains of *P. aeruginosa* were grown on LB agar supplemented with 1.5% (w/v) skimmed milk. Plates were incubated at 37°C in a static incubator for 24h, after which the diameter of the zones of clearance (halos) surrounding 15 single colonies was measured.

### Cell size

Cells were Gram stained directly from a single colony grown on LB agar overnight at 37 °C. Cells were then visualised using an Olympus CX-21 light microscope with attached digital camera. Cell size was determined using ImageFocus 3.0 software calibrated using a stage micrometer.

## Results

Eight physiological and virulence-associated phenotypes were assessed across the ΔNQO strains, with the complete dataset summarised in Table 1. Phenotypes showing significant differences relative to the parental strain are presented in Figures 1-7, together with the corresponding complementation data where available. Results for all phenotypes, including those showing no significant differences or significant difference but no reversion when complemented are provided in Supplementary Figures S1–S8.

**Figure 1:**
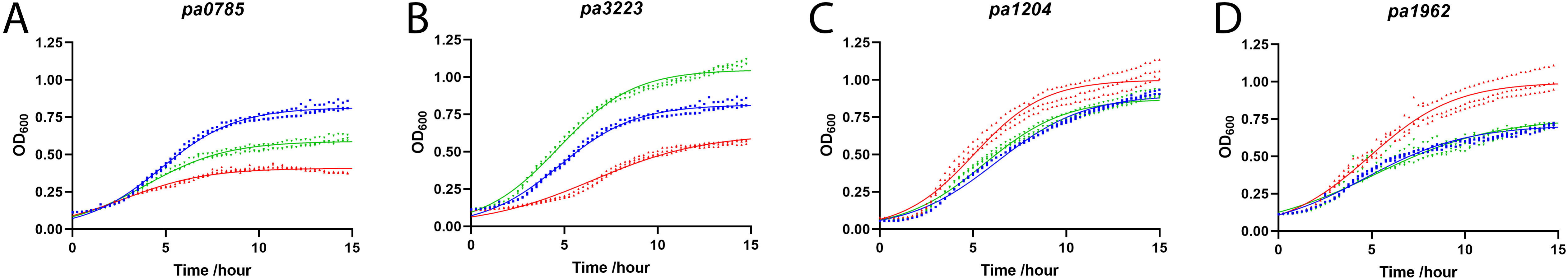
Growth profiles of ΔNQO strains of *P. aeruginosa*. In all cases the blue growth curve is the WT strain, red the ΔNQO strain and green the complemented strain (colour coding remains consistent across all figures). Graphs represent growth curves for the following ΔNQO strains (A) Δ*pa0785*, (B) Δ*pa3223*, (C) Δ*pa1204* and (D) Δ*pa1962*. Fitting is shown to three independent replicates. Growth curve analysis was performed using the Logistic Growth analysis. In all cases fitting gave an r^2^ ≥ 0.97. Significance was assumed where no overlap of 95% confidence intervals was predicted.

To test whether NQOs play a role in mitigating oxidative stress, the MIC of the ROS generating pesticide paraquat was determined for all *P. aeruginosa* ΔNQO strains and their complemented counterparts. In microbroth dilution experiments only three ΔNQO strains showed changes in sensitivity to paraquat. The MICs of the *P. aeruginosa* strains Δ*pa0785*, Δ*pa1962* and Δ*pa2580* were 125 μg/mL compared to the parental strain’s MIC of 250 μg/mL. In all cases where the MIC changed, complementation of the relevant NQOs returned the MICs to that of the parental strain.

The most readily apparent change associated with the ΔNQO strains were changes in growth phenotype. Six of the eight ΔNQO strains show significantly altered growth phenotypes compared to the parental strain, however only four of these show reversion upon complementation (Fig 1). For modelling of lag phase, maximum growth rate and final cell density Δ NQO strain growth curves were fitted via the Logistic growth analysis, fits are shown in figure 1. Of the four ΔNQO strains showing significant alterations in growth phenotypes and reversion of phenotype upon complementation (Fig. 1). Δ*pa0785* reached approximately 50% of the parental final cell density, without significant changes in maximum growth rate or lag phase. Δ*pa3223* showed an approximately 25% reduction in final cell density, accompanied by a ∼50% longer lag phase and ∼33% reduction in maximum growth rate. In contrast, Δ*pa1962* showed ∼30% greater final cell density and a ∼15% increase in maximum growth rate. Δ*pa1204* showed a modest ∼10% increase in final cell density and ∼20% shorter lag phase, without a significant change in maximum growth rate.

Four of the eight ΔNQO strains showed significantly altered swimming motility which is reverted in the complemented strains (Fig. 2). Swimming was significantly reduced in Δ*pa0785* and Δ*pa0949* by ∼20-25%, and in Δ*pa4975* by ∼40%, whereas Δ*pa1962* showed an ∼36% increase relative to the parental strain. Complementation of Δ*pa1962* restored swimming to parental levels, whereas complementation of Δ*pa0785*, Δ*pa0949* and Δ*pa4975* increased swimming beyond that of WT. Swarming motility was also significantly reduced in three ΔNQO strains, Δ*pa0785*, Δ*pa1204* and Δ*pa2280* (Fig. 3). Δ*pa0785* was therefore the only mutant showing significant reductions in both swimming and swarming.

**Figure 2:**
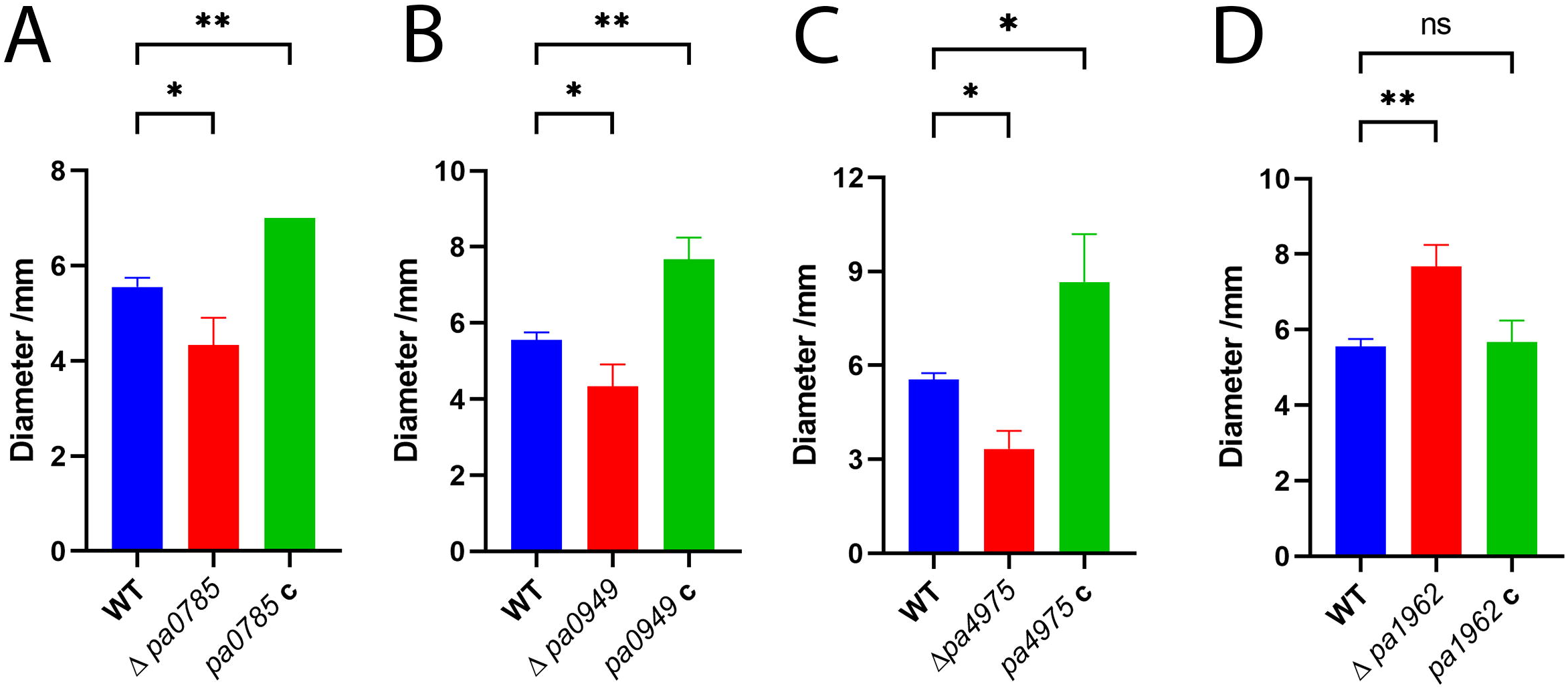
Measuring the effect of NQO gene deletion on *P. aeruginosa* swimming Graphs show changes in swimming for the following ΔNQO strains: (A) Δ*pa0785,* (B) Δ*pa0949* and (C) Δ*pa4975 and (D)* Δ*pa1962*. Error bars represent standard deviation where n = 3. Significance was determined via a one-way ANOVA with post-hoc Tukey test performed in GraphPad Prism v. 8.0.1, * p ≤ 0.05, ** p ≤ 0.01 and ns = no significant difference.

**Figure 3:**
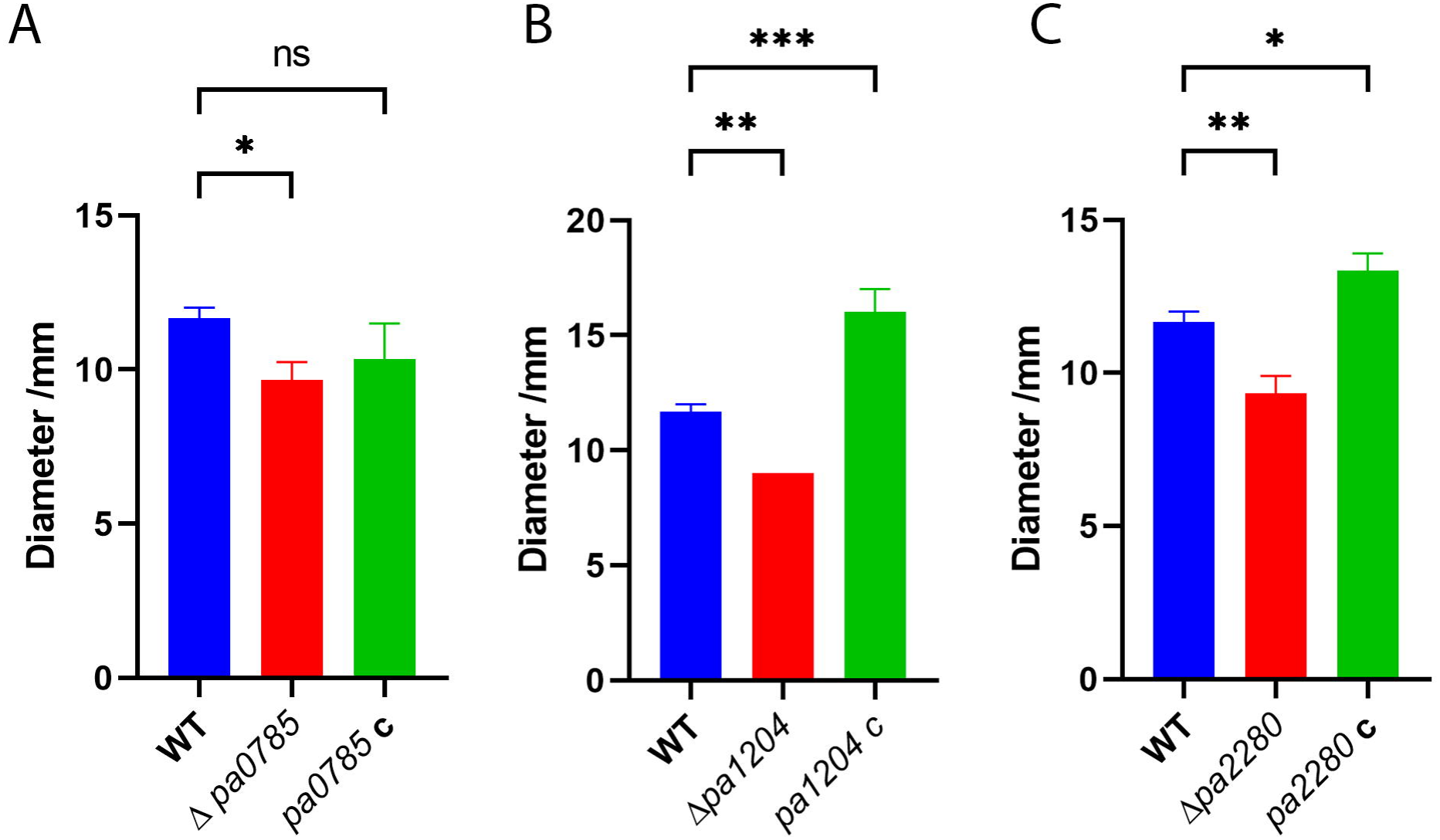
Measuring the effect of NQO gene deletion on *P. aeruginosa* swarming. Significant changes in swarming were observed in three of the eight NQO gene deletion strains compared to the WT strain: (A) Δ*pa0785* (B) Δ*pa1204* and (C) Δ*pa2280*. Error bars represent standard deviation where n = 3. Significance was determined via a one-way ANOVA with post-hoc Tukey test performed in GraphPad Prism v. 8.0.1, * p ≤ 0.05, ** p ≤ 0.01, *** p ≤ 0.001 and ns = no significant difference.

Complementation of Δ*pa0785* restored swarming to a level not significantly different from the WT, whereas the Δ*pa1204* and Δ*pa2280* complements exceeded parental swarming levels. In contrast, Δ*pa0949,* despite showing reduced swimming, exhibited no significant change in swarming.

Biofilm formation was significantly reduced in four of the eight ΔNQO strains after 24 h growth in LB (Fig. 4). Overall biofilm biomass decreased by approximately 50% in Δ*pa0785* and Δ*pa3223*, and by approximately two-thirds in Δ*pa2580* and Δ*pa2280* relative to the parental strain. Complemented strains showed increased biofilm formation relative to the corresponding knockouts, although the extent of rescue varied - Δ*pa2280* returned to approximately parental levels, whereas Δ*pa0785* and Δ*pa2580* showed partial recovery and the Δ*pa3223* complemented strain exceeded the parental phenotype.

**Figure 4:**
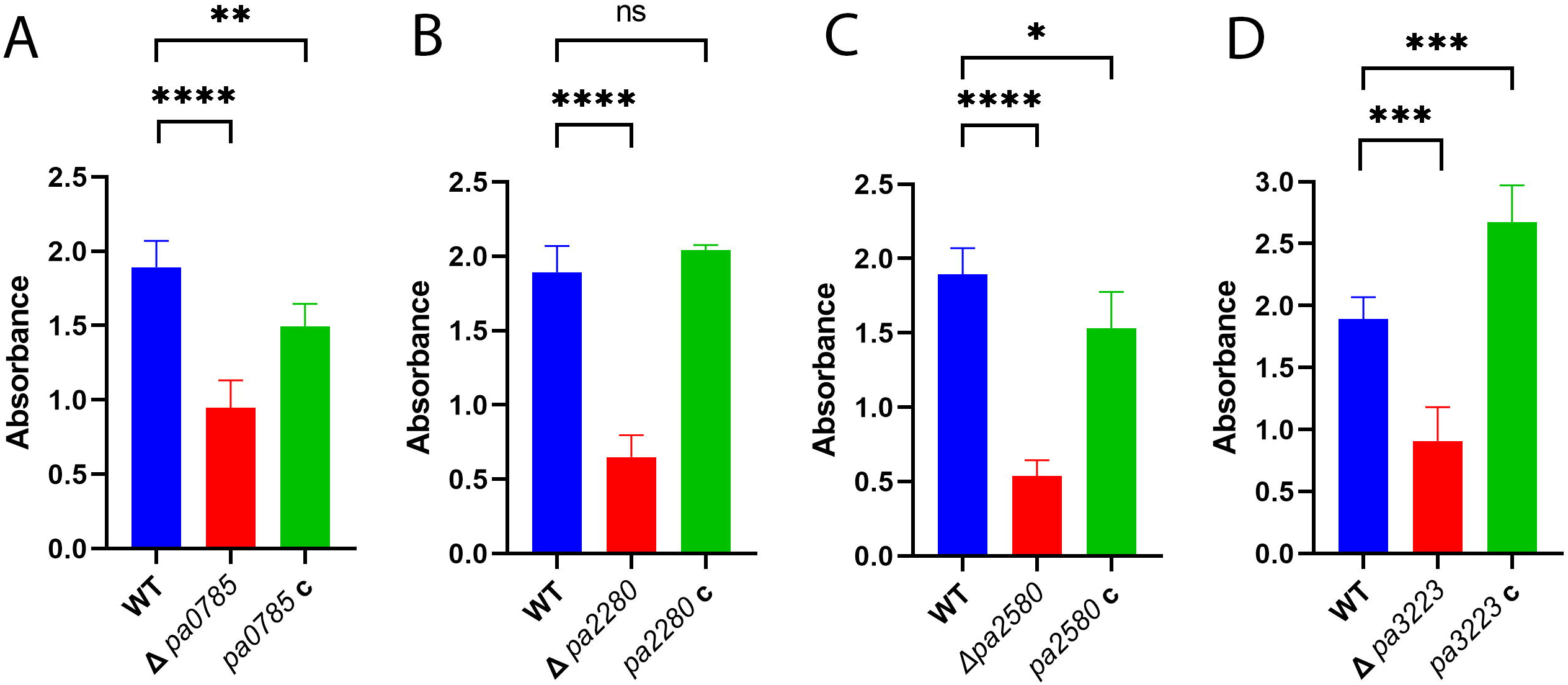
Measuring the effect of NQO gene deletion on *P. aeruginosa* biofilm formation Graphs show biofilm formation of ΔNQO strains. (A) Δ*pa0785,* (B) Δpa*2280* and (C) Δ*pa2580* and (D) Δ*pa3223* relative to the WT. Error bars represent standard deviation where n = 5. Significance was determined via a one-way ANOVA with post-hoc Tukey test performed in GraphPad Prism v. 8.0.1, * p ≤ 0.05, ** p ≤ 0.01, *** p ≤ 0.001 and ns = no significant difference.

Pyocyanin production, normalised to cell density, was significantly reduced in four of the eight ΔNQO strains following overnight growth in LB (Fig. 5 and Fig S5). Production was reduced by ∼55% in Δ*pa1962*, ∼35-40% in Δ*pa2580* and Δ*pa0949,* and ∼23% in Δ*pa4975* relative to the parental strain. Complementation produced variable recovery - Δ*pa4975* returned to approximately WT levels, Δ*pa2580* showed partial recovery but remained significantly different from the parental strain, whereas Δ*pa1962* remained substantially below parental levels and the Δ*pa0949* phenotype was not rescued. No significant change in pyocyanin production was observed for Δ*pa0785*, Δ*pa1204*, Δ*pa2280* or Δ*pa3223*.

**Figure 5:**
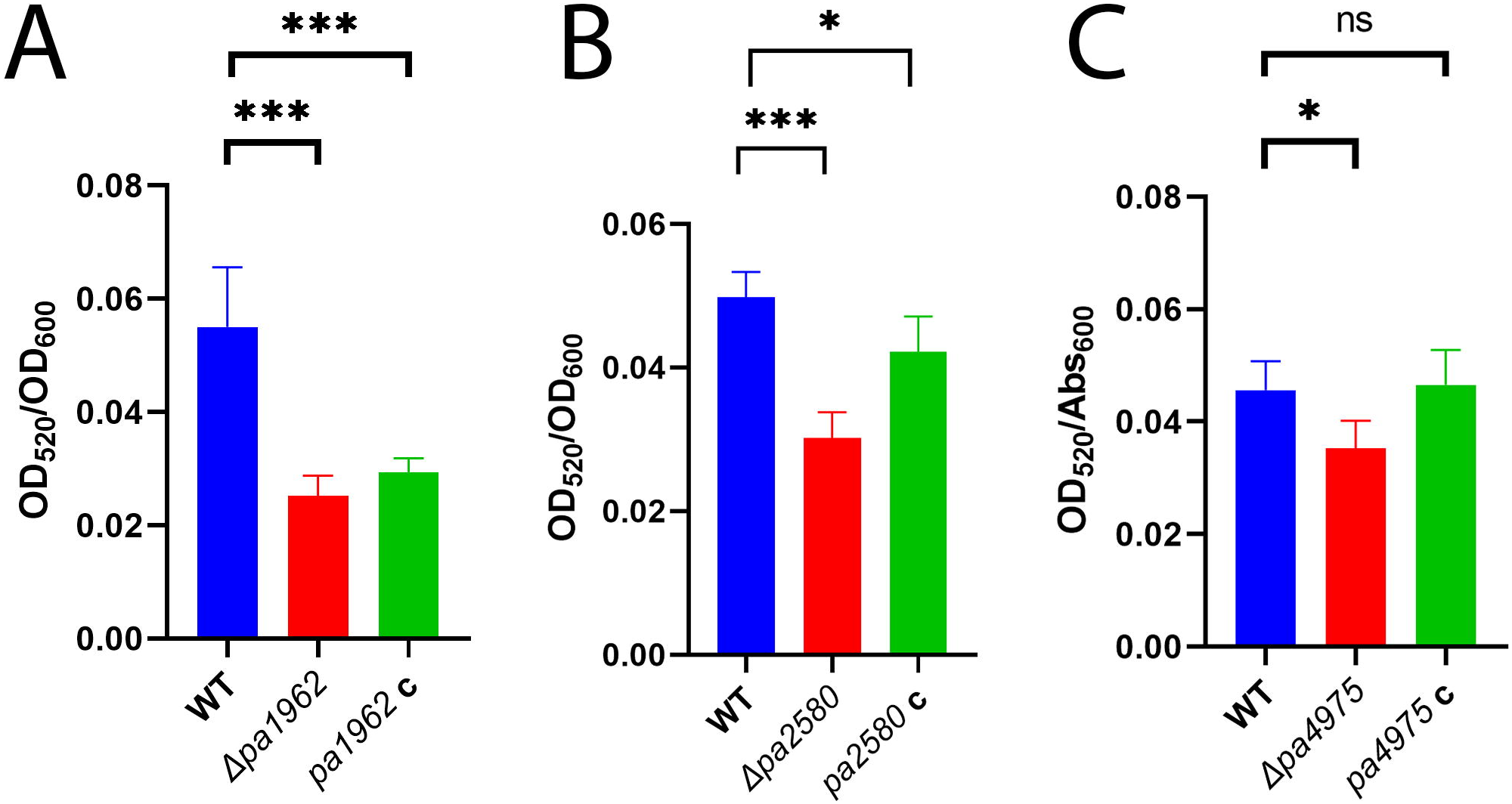
Measuring the effect of NQO gene deletion on *P. aeruginosa* pyocyanin production Graphs represent pyocyanin production for the following strains (A) Δ*pa1962*, (B) Δ*pa2580* and (C) Δ*pa4975*. Error bars represent standard deviation where n = 5. Significance was determined via a one-way ANOVA with post-hoc Tukey test performed in GraphPad Prism v. 8.0.1, * p ≤ 0.05, ** p ≤ 0.01, *** p ≤ 0.001 and ns = no significant difference.

Extracellular proteolytic activity, used as a proxy for protease secretion, was measured by the diameter of hydrolysis zones on skimmed-milk agar (Fig. 6 and Fig. S6) and was significantly altered in six of the eight ΔNQO strains. Δ*pa0785*, Δ*pa0949*, Δ*pa1204*, Δ*pa2280* and Δ*pa3223* showed modest increases of approximately 10-15% in halo diameter relative to the parental strain. In contrast, Δ*pa1962* showed an approximately 35% reduction in halo diameter and produced a visibly hazier zone of hydrolysis, consistent with reduced extracellular proteolytic activity. Complementation restored the altered halo phenotype towards parental levels in the affected strains. No significant changes were observed for Δ*pa2580* and Δ*pa4975*.

**Figure 6:**
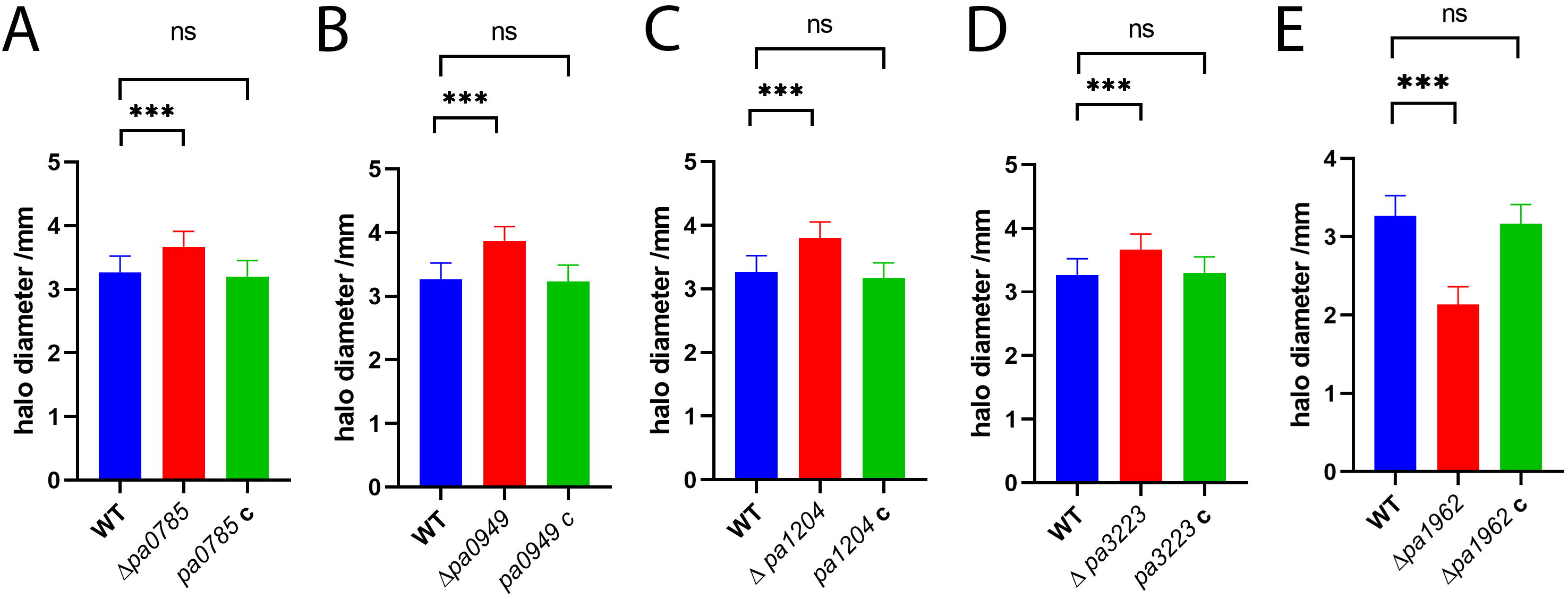
**Measuring the effect of NQO gene deletion on extracellular protease activity by *P. aeruginosa.*** Graphs represent the following strains (A) Δ*pa0785*, (B) Δ*pa0949* and (C) Δ*pa1204*, (D) Δ*pa2280* (E) *pa3223* and (F) Δ*pa1962*. Error bars represent standard deviation where n = 15. Significance was determined via a one-way ANOVA with post-hoc Tukey test performed in GraphPad Prism v. 8.0.1, *** p ≤ 0.001 and ns = no significant difference.

**Figure 7:**
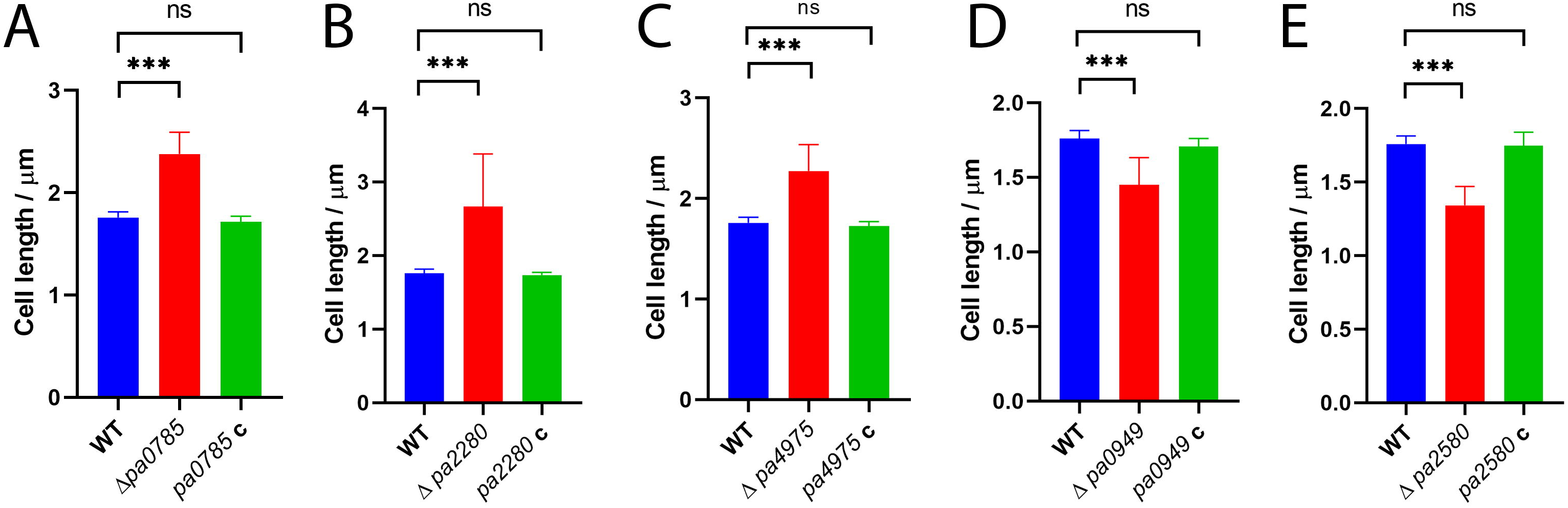
Measuring the effect of NQO gene deletion on *P. aeruginosa* cell length. Graphs show data for cells from strains (A) Δ*pa0785*, (B) Δ*pa2280,* (C) Δ*pa4975*, (D) Δ*pa0949* and (E) Δ*pa2580*. Error bars represent standard deviation where n = 10. Significance was determined via a one-way ANOVA with post-hoc Tukey test performed in GraphPad Prism v. 8.0.1, * p ≤ 0.05, ** p ≤ 0.01, *** p ≤ 0.001 and ns = no significant difference.

Cell length was significantly altered in five of the eight ΔNQO strains grown on LB agar (Fig. 7 and Fig. S7). Δ*pa0785*, Δ*pa2280* and Δ*pa4975* showed increased cell length, whereas Δ*pa0949* and Δ*pa2580* showed decreased cell length relative to the parental strain. Δ*pa2280* showed the largest increase (∼50%), while Δ*pa0785* increased by ∼35%; the reductions observed for Δ*pa0949* and Δ*pa2580* were more modest (∼20%). Complementation restored all five plate-associated phenotypes to levels not significantly different from the parental strain.

Because altered cell length could affect the relationship between optical density and viable cell number, CFU/mL was determined at an OD600 of 0.1 for each ΔNQO strain. No significant differences relative to the parental strain were observed.

## Discussion

This study provides a systematic assessment of the contribution of eight NQOs to *Pseudomonas aeruginosa* physiology using targeted gene deletion and genetic complementation. Loss of individual NQOs affected growth, motility, biofilm formation, pyocyanin production, extracellular proteolytic activity and cell morphology, but the direction and magnitude of these effects varied markedly between mutants. Some phenotypes were restored by complementation, whereas others showed only partial rescue or over-complementation. Collectively, these findings indicate that bacterial NQOs are not functionally interchangeable but instead make distinct contributions to *P. aeruginosa* physiology and virulence-associated behaviour.

Oxidative-stress defence appears to contribute to the function of some NQOs but cannot explain the full phenotype spectrum. Deletion of *pa0785*, *pa1962* or *pa2580* reduced the paraquat MIC two-fold, with complementation restoring parental susceptibility, supporting a role for these enzymes in oxidative-stress tolerance. This is consistent with previous studies associating bacterial NQOs with antioxidant defence (Wang and Maier, 2004;Gonzalez *et al*., 2005;Green *et al*., 2014;Rossi *et al*., 2021). However, the remaining mutants showed no change in paraquat sensitivity despite substantial effects on other phenotypes. Growth effects were similarly heterogeneous: Δ*pa0785* and Δ*pa3223* showed reduced final culture density, with Δ*pa3223* additionally exhibiting a longer lag phase and lower maximum growth rate, whereas Δ*pa1962* and Δ*pa1204* showed enhanced growth parameters. These opposing effects argue against a simple model in which NQO loss causes increased oxidative damage followed by a general reduction in fitness.

The motility and biofilm data reinforce this gene-specific picture. Δ*pa0785* was the only mutant with reductions in both swimming and swarming, whereas Δ*pa0949* showed reduced swimming without altered swarming. Conversely, Δ*pa1962* showed increased swimming, despite belonging to the same azoreductase family as PA0785. Δ*pa1204* and Δ*pa2280* showed selective reductions in swarming. Although oxidative-stress pathways are known to influence motility in *P. aeruginosa* (Van Laar et al., 2018;Ben Ghorbal et al., 2023), these opposing phenotypes suggest that individual NQOs affect motility through distinct physiological pathways rather than through a common antioxidant mechanism. *Δpa0785*, *Δpa2280, Δ2580* and *Δpa3223* all showed significant reductions in biofilm formation with all showing significant restoration of phenotype upon complementation. The absence of a biofilm phenotype in Δ*pa0949* is also notable given previous reports linking WrbA homologues to biofilm formation in *E. coli* and *Salmonella* (Moshiri *et al*., 2018;Rossi *et al*., 2021), illustrating that NQO function cannot necessarily be extrapolated directly between species.

NQO deletion also affected secreted virulence-associated factors. Pyocyanin production was reduced in Δ*pa1962*, Δ*pa2580*, Δ*pa0949* and Δ*pa4975*, with the largest reduction observed for Δ*pa1962*. Complementation produced variable recovery, ranging from an approximately parental phenotype in Δ*pa4975* to partial or absent rescue in other strains. Since pyocyanin contributes to tissue damage and pathogenicity in experimental infection models (Lau *et al*., 2004), these reductions justify testing the corresponding mutants in host models, but they should not themselves be interpreted as demonstrating reduced virulence. The strong Δ*pa1962* phenotype may be mechanistically interesting because PA1962 uses NADH as a cofactor (Ryan *et al*., 2010), while perturbation of NADH homeostasis has been associated with altered pyocyanin production in *P. aeruginosa* (Arce-Rodríguez *et al*., 2022). Direct measurement of the NADH/NAD^+^ ratio would be required to test this hypothesis.

Extracellular proteolytic activity showed a similarly heterogeneous response. Five mutants displayed modest increases in skimmed-milk hydrolysis, whereas Δ*pa1962* showed an approximately 35% reduction together with a visibly hazier hydrolysis zone. Because this assay reports extracellular proteolytic activity rather than protease secretion directly, differences in enzyme abundance, activity, diffusion or growth could contribute to the phenotype. Nevertheless, Δ*pa1962* is particularly notable because it combines marked reductions in pyocyanin and extracellular proteolysis with increased growth and swimming. Thus, loss of this NQO suppresses some virulence-associated outputs while enhancing other bacterial behaviours, demonstrating why the net effect on pathogenicity cannot be inferred from any single assay.

Cell morphology was also affected, Δ*pa0785*, Δ*pa2280* and Δ*pa4975* were elongated, whereas Δ*pa0949* and Δ*pa2580* were shorter. Although bacterial morphology can influence host-cell interactions (Peterson *et al*., 2024), its relevance to *P. aeruginosa* virulence remains to be established experimentally.

From a therapeutic perspective, the present data argue for evaluating individual NQOs rather than the family as a whole. PA2580/MdaB is of particular interest because its deletion reduces biofilm formation and pyocyanin production without producing the pronounced growth defects observed for some azoreductase mutants, while also increasing paraquat sensitivity. Previous studies have similarly linked MdaB homologues to oxidative-stress resistance and infectivity (Wang and Maier, 2004;Kraemer *et al*., 2009). The conservation of MdaB among the Gram-negative species examined here (Fig. S8) may also offer opportunities for broader inhibitor development, although sequence conservation alone does not establish druggability or inhibitor breadth. The azoreductases present a more complex picture. Δ*pa0785* affects oxidative-stress tolerance, growth, motility and biofilm formation, but its substantial growth defect complicates interpretation as a purely anti-virulence phenotype. Δ*pa3223* similarly combines reduced growth with reduced biofilm formation, whereas Δ*pa1962* reduces pyocyanin and extracellular proteolysis while increasing growth and swimming. Existing structural information and enzymatic assays for bacterial azoreductases (Wang *et al*., 2007) nevertheless make this family amenable to further inhibitor studies. Their low sequence identity to human NQOs may assist the development of selective compounds, but direct comparison of binding-site architecture and profiling against human NQO1 and NQO2 would be necessary to demonstrate selectivity.

The molecular mechanisms linking NQOs to these phenotypes remain unresolved. Changes in quinone metabolism, NAD(P)H balance or ROS handling may contribute, but the weak correspondence between paraquat sensitivity and the broader phenotype profiles indicates that additional mechanisms are likely. Protein-interaction studies in *E. coli* have identified multiple binding partners for homologues of several NQOs (Babu *et al*., 2018), raising the possibility of broader regulatory or metabolic roles, although this remains speculative in *P. aeruginosa*. Future work should therefore focus on mechanistic measurements such as intracellular redox-state analysis, metabolomics and protein-interaction studies, together with infection models capable of determining the net effect of individual NQO deletions on colonisation and disease.

This study establishes that bacterial NQOs make substantial but highly gene-specific contributions to *P. aeruginosa* physiology and to multiple processes associated with pathogenesis. Importantly, the breadth and opposing direction of the observed phenotypes show that these effects cannot be explained simply by a shared role in oxidative stress defence but instead point to distinct physiological functions for individual NQOs. This provides a framework for prioritising specific enzymes rather than treating the NQO family as a single functional class. Among these, PA2580/MdaB and selected azoreductases emerge as particularly interesting candidates for further investigation, although their therapeutic relevance will require validation beyond gene deletion. Future work should determine the molecular basis of the observed phenotypes through direct analysis of cellular redox state, metabolism and protein-interaction networks, establish whether these effects are conserved across diverse *P. aeruginosa* strains, and test their consequences in appropriate infection models. Ultimately, pharmacological inhibition will be required to determine whether targeting individual NQOs can reproduce the favourable deletion phenotypes while maintaining selectivity over human NQOs. Together, these findings broaden the recognised physiological roles of bacterial NQOs beyond oxidative-stress defence and identify this poorly explored enzyme family as a potential source of new targets for anti-virulence and antimicrobial development.

## Acknowledgements

*P. aeruginosa* strain PAO1 was a gift from Prof Darren Smith (University of Northumbria). pFOGG and pNUES20 were gifts from Dr Emmanuelle Severi (University of Northumbria). We thank Prof Edith Sim (University of Oxford) for her helpful suggestions and guidance.

## Data Availability Statement

All data used to produce the figures in this article have been made available via FigShare at DOI: 10.6084/m9.figshare.33936598.

---

**Figure S1:**
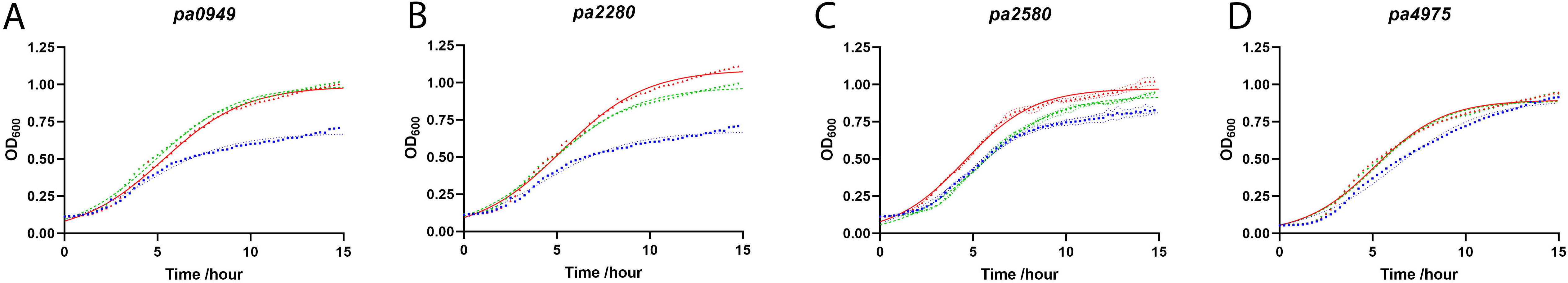
**Growth profiles of ΔNQO strains of *P. aeruginosa***. In all cases the blue growth curve is the WT strain, red the ΔNQO strain and green the complemented strain (colour coding remains consistent across all figures). Graphs represent growth curves for the following ΔNQO strains (A) Δ*pa0949*, (B) Δ*pa2280*, (C) Δ*pa2580* and (D) Δ*pa4975*. Fitting is shown to three independent replicates. Growth curve analysis was performed using the Logistic Growth analysis. In all cases fitting gave an r^2^ ≥ 0.97.

**Figure S2:**
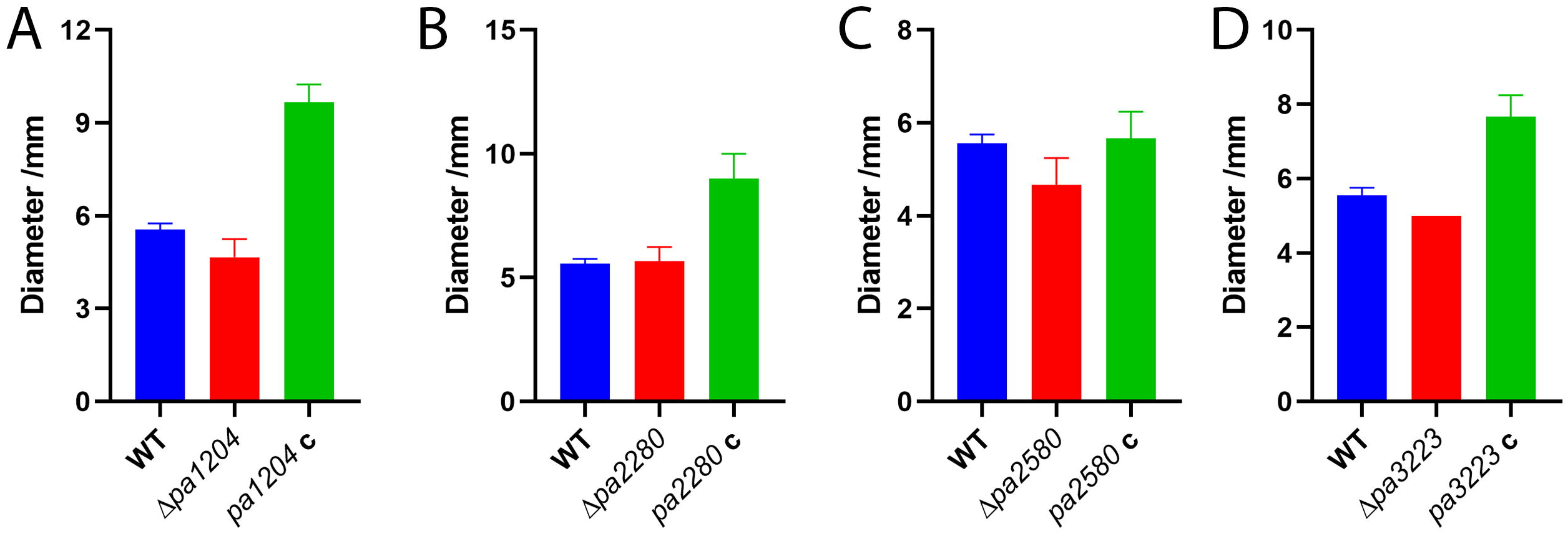
Measuring the effect of NQO gene deletion on *P. aeruginosa* swimming Graphs show changes in swimming for the following ΔNQO strains: (A) Δ*pa1962,* (B) Δ*pa2280*, (C) Δ*pa2580 and (D) pa3223*. Error bars represent standard deviation where n = 3. Significance was determined via a one-way ANOVA with post-hoc Tukey test performed in GraphPad Prism v. 8.0.1, * p ≤ 0.05, ** p ≤ 0.01, *** p ≤ 0.001 and ns = no significant difference.

**Figure S3:**
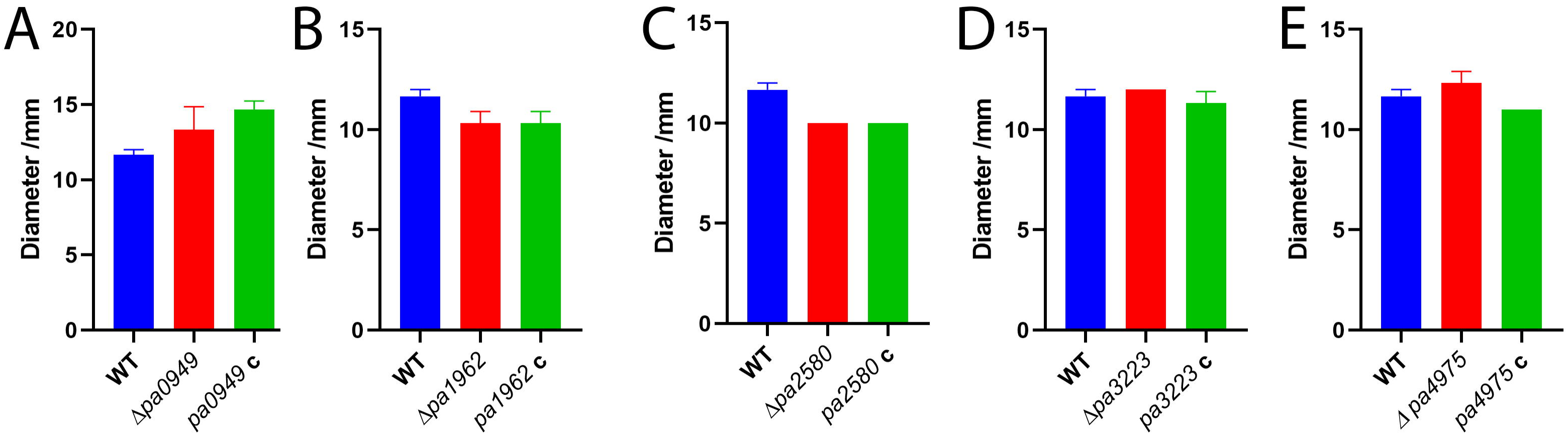
Measuring the effect of NQO gene deletion on *P. aeruginosa* swarming Graph showing (A) Δ*pa0949* (B) Δ*pa1962*, (C) Δ*pa2580*, (D) Δ*pa3223* and (E) Δ*pa4976.* Error bars represent standard deviation. Significance was determined via a one-way ANOVA with post-hoc Tukey test performed in GraphPad Prism v. 8.0.1, * p ≤ 0.05, ** p ≤ 0.01, *** p ≤ 0.001 and ns = no significant difference.

**Figure S4:**
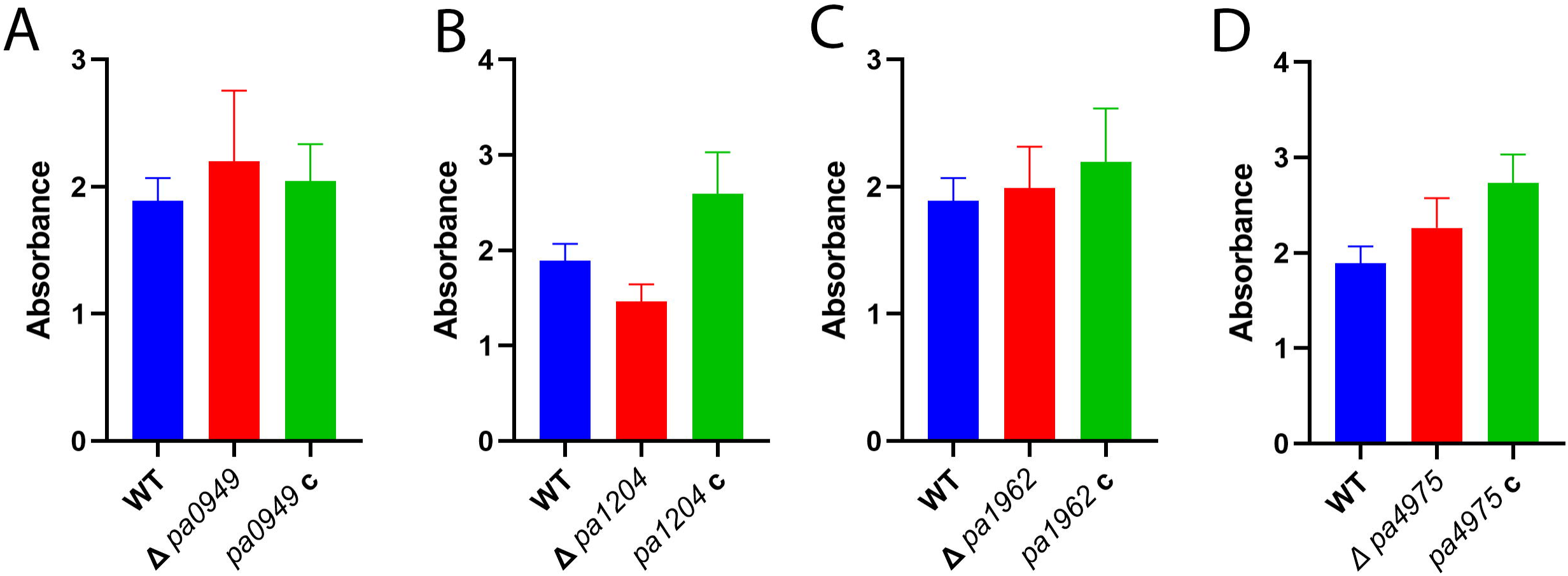
Measuring the effect of NQO gene deletion on *P. aeruginosa* biofilm formation Graphs show biofilm formation of ΔNQO strains (A) Δ*pa0949,* (B) Δpa*1204*, (C) Δ*pa1962* and (D) Δ*pa4975* relative to the WT. Error bars represent standard deviation where n = 5. Significance was determined via a one-way ANOVA with post-hoc Tukey test performed in GraphPad Prism v. 8.0.1, * p ≤ 0.05, ** p ≤ 0.01, *** p ≤ 0.001 and ns = no significant difference.

**Figure S5:**
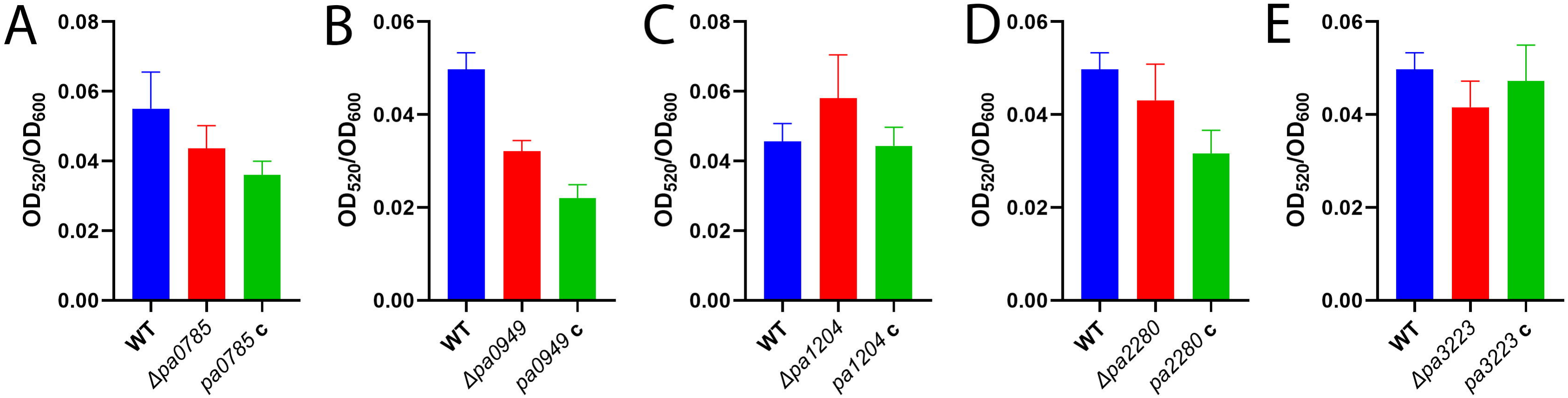
Measuring the effect of NQO gene deletion on *P. aeruginosa* pyocyanin production Graphs represent pyocyanin production for the following strains (A) Δ*pa0785*, (B) Δ*pa0949* and (C) Δ*pa1204* (D) Δ*pa2280* and (E) Δ*pa3223*. Error bars represent standard deviation where n = 5. Significance was determined via a one-way ANOVA with post-hoc Tukey test performed in GraphPad Prism v. 8.0.1, * p ≤ 0.05, ** p ≤ 0.01, *** p ≤ 0.001 and ns = no significant difference.

**Figure S6:**
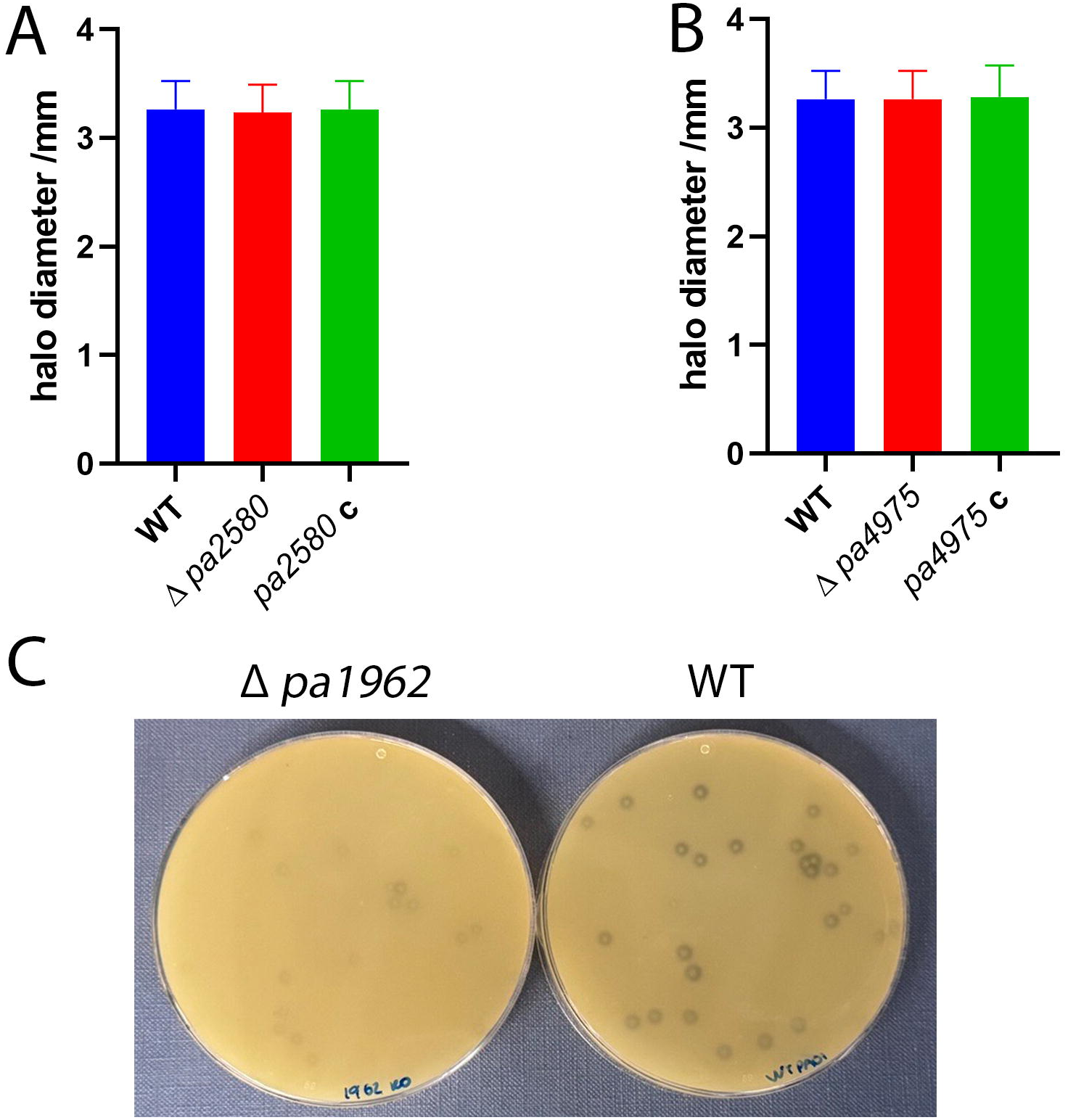
**Measuring the effect of NQO gene deletion on extracellular protease activity by *P. aeruginosa.*** Graphs represent the following strains (A) Δ*pa2580* and (B) Δ*pa4975*. Error bars represent standard deviation where n = 15. (C) Shows images of parental and Δ*pa1962 P. aeruginosa* strains growing on LB skimmed milk agar plates illustrating the haziness of the halos generated by the Δ*pa1962* strain. Significance was determined via a one-way ANOVA with post-hoc Tukey test performed in GraphPad Prism v. 8.0.1, * p ≤ 0.05, ** p ≤ 0.01, *** p ≤ 0.001 and ns = no significant difference.

**Figure S7:**
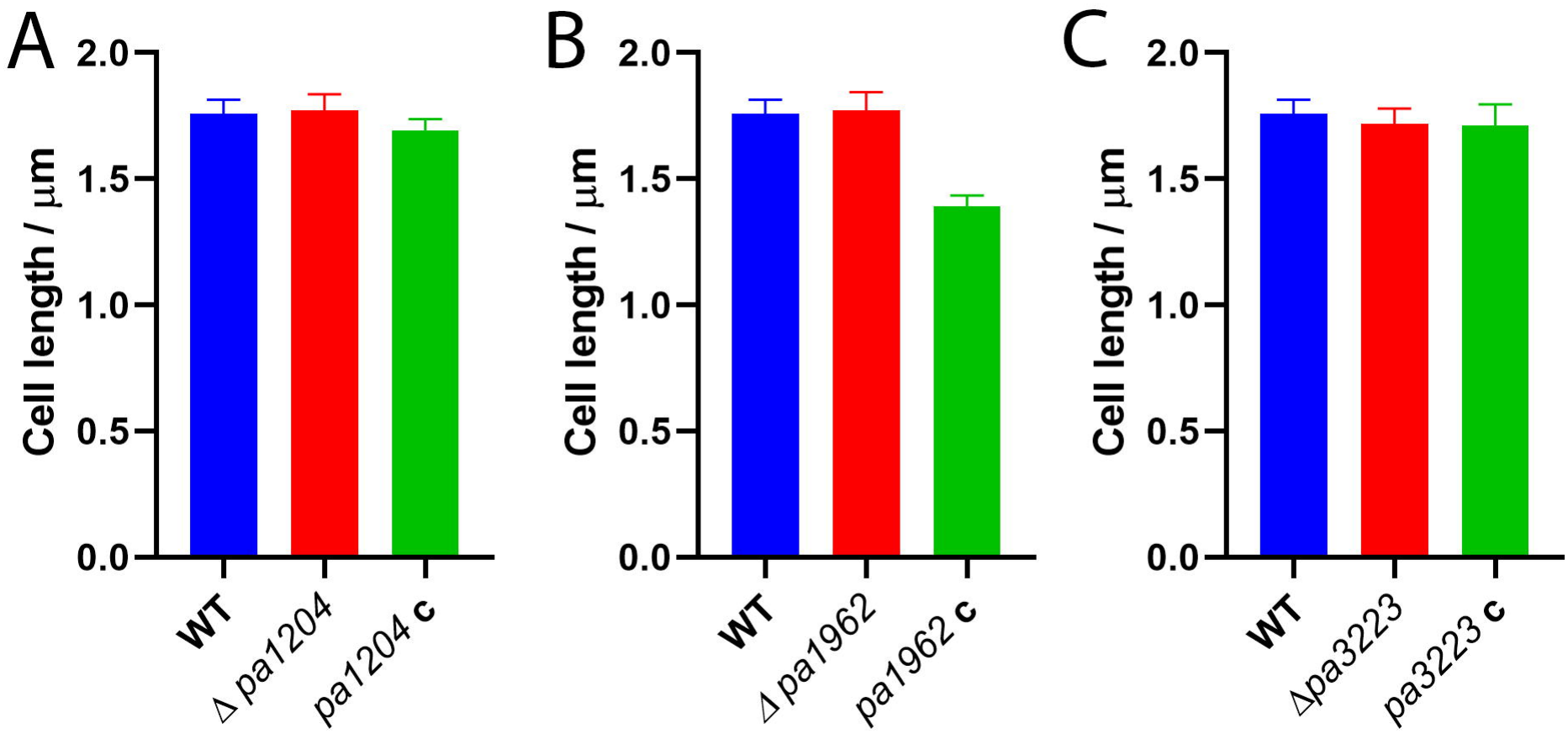
**Measuring the effect of NQO gene deletion on *P. aeruginosa* cell length from plates** Graphs show data for cells from strains (A) Δ*pa1204*, (B) Δ*pa1962* and (C) Δ*pa3223*. Error bars represent standard deviation where n = 10. Significance was determined via a one-way ANOVA with post-hoc Tukey test performed in GraphPad Prism v. 8.0.1, * p ≤ 0.05, ** p ≤ 0.01, *** p ≤ 0.001 and ns = no significant difference.

**Figure S8:**
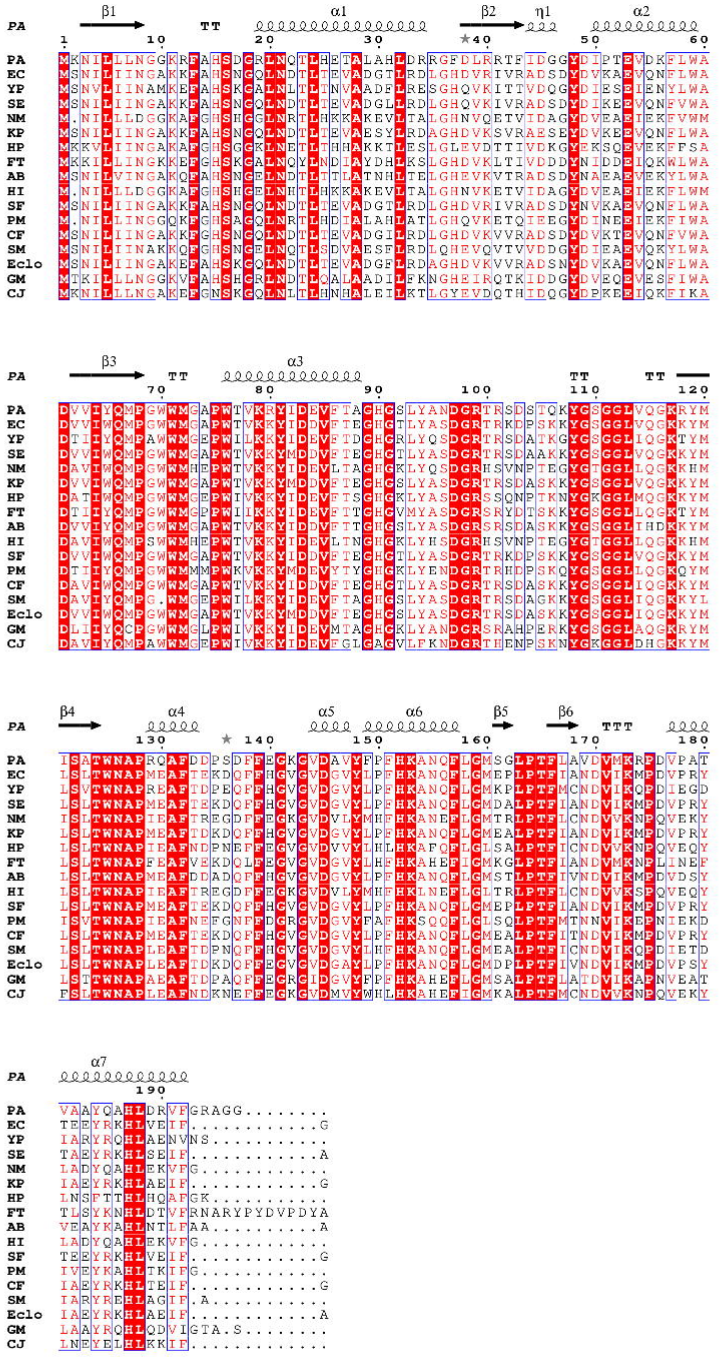
Protein sequence conservation of MdaB proteins across Gram-negative bacteria. The sequence alignment was performed in T-Coffee (Di Tommaso *et al*., 2011) and the alignment was visualised in ESPript 3.2 (Gouet *et al*., 1999). The sequences are from the following organisms: PA - *P. aeruginosa* (PA2580), EC – *E. coli*, YP – *Yersinia pestis*, SE – *S. enterica*, NM – *Neisseria meningitidis*, KP – *K. pneumoniae*, CJ *Campylobacter jejuni*, HP – *H. pylori*, FT – *F. tularensis*, AB – *Acinetobacter baumannii*, HI – *Haemophilus influenzae*, SF - *Shigella flexneri*, PM – *Proteus mirabilis*, CF - *Citrobacter freundii*, SM - *Serratia marcescens*, Eclo - *Enterobacter cloacae* and GM - *Gluconobacter oxydans*.

**Supplementary Table 1:**
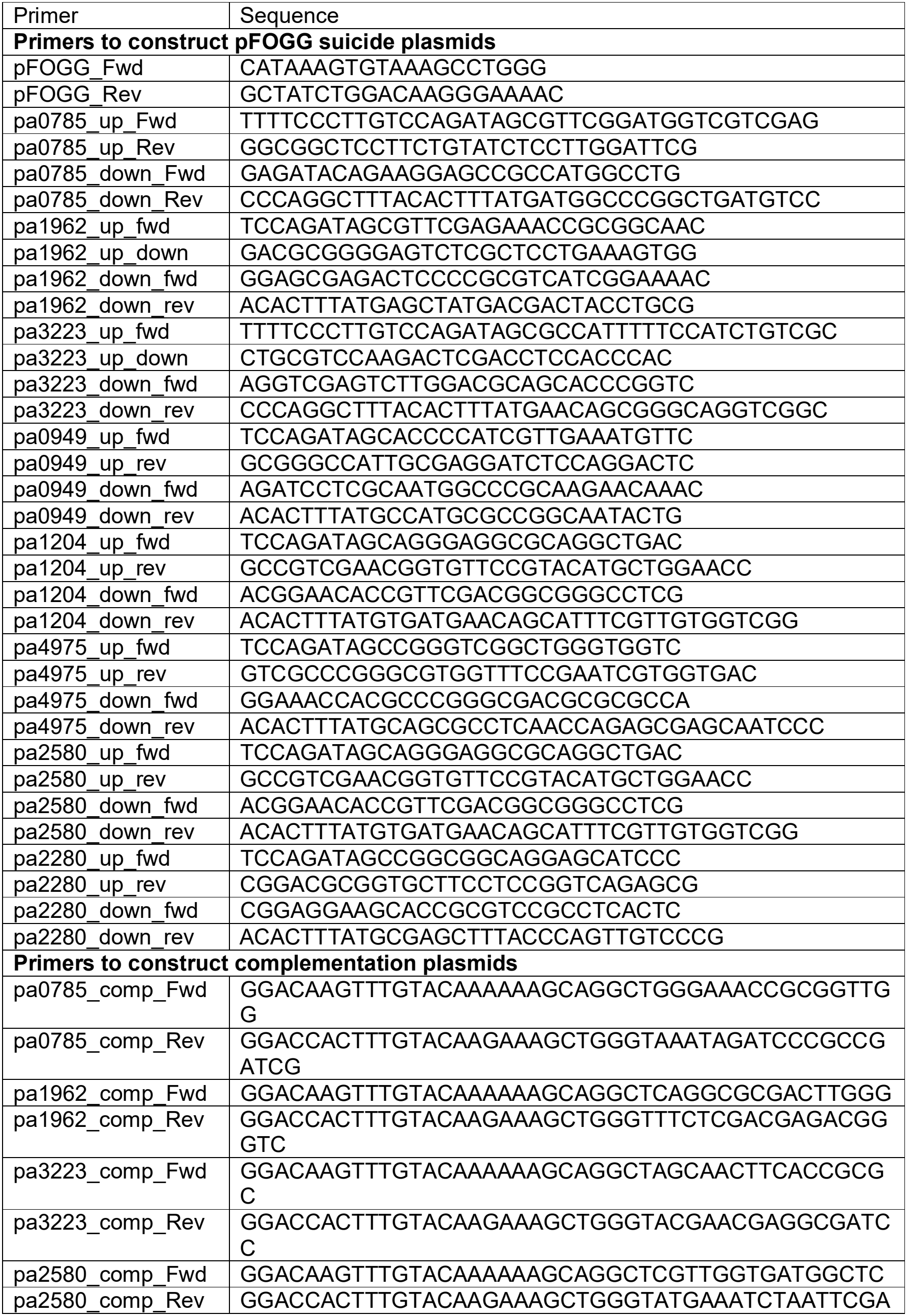
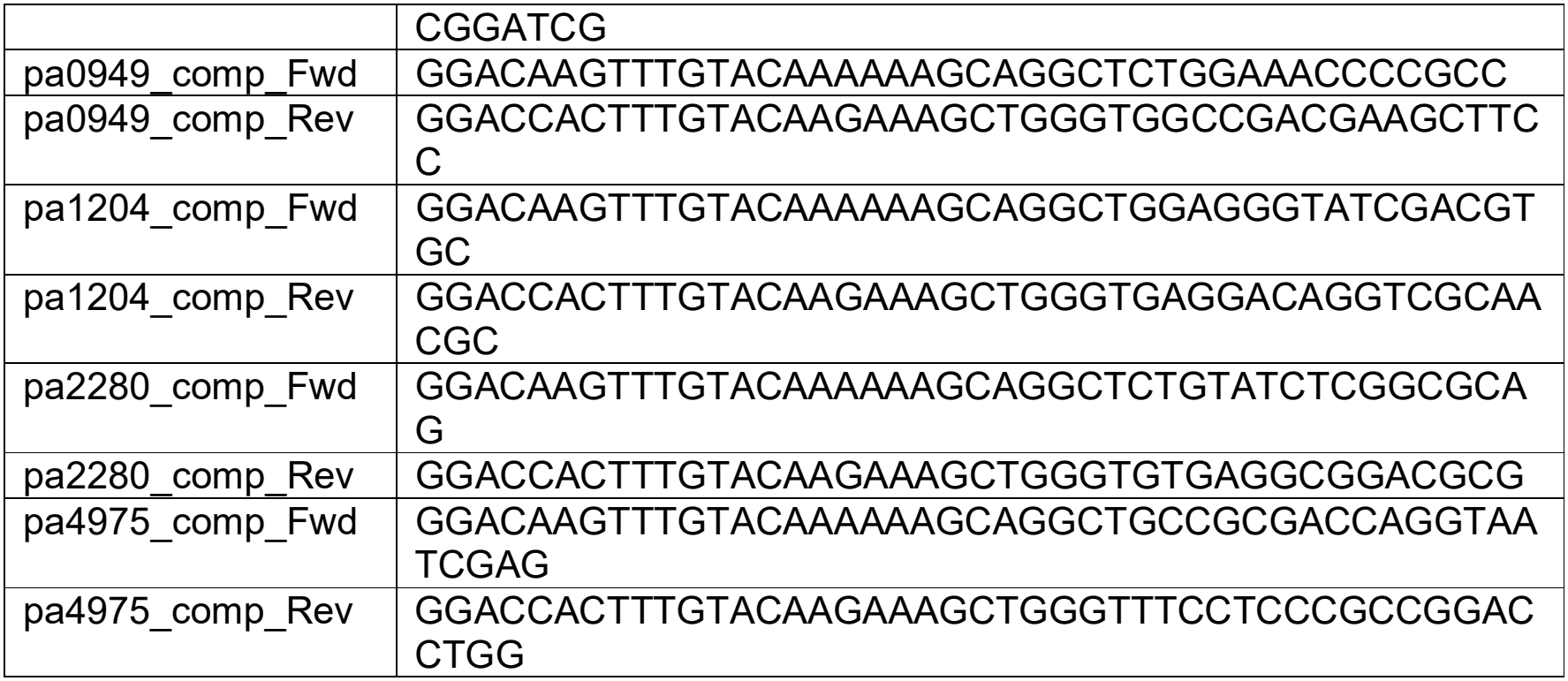
Primer Sequences.

